# BulkBridge: a unified framework for decoding bulk transcriptomes into proteomes using contextual gene representations

**DOI:** 10.64898/2026.12.17.774781

**Authors:** Boming Kang, Qintong Fei, Jiachen Ye, Chunmei Cui, Qinghua Cui

## Abstract

Protein abundance can reveal disease characteristics that RNA expression cannot capture, yet most bulk RNA sequencing cohorts lack matched proteomic measurements. Predictors can partially compensate for this gap by inferring protein abundance from measured RNA expression, however, traditional methods largely fail to capture expression patterns specific to individual proteins. Here we present BulkBridge, a machine learning framework for estimating relative protein abundance from bulk RNA profiles. For each target protein, BulkBridge extracts a contextual representation of the encoding gene from BulkFormer, a foundation model pretrained on bulk transcriptomes. A protein-specific tabular regressor then uses paired RNA–protein measurements to relate this representation, together with RNA principal component scores, to protein abundance. Across held-out cell lines, mean per-protein Pearson correlations reached 0.561 in ProCan-DepMapSanger and 0.592 in the Cancer Cell Line Encyclopedia (CCLE), exceeding the best comparators by 15.7% and 16.7%, respectively. BulkBridge tracked abundance across samples for many proteins with weak cognate RNA–protein correlations. In intrahepatic cholangiocarcinoma, predictions for held-out patients recovered selected associations between measured protein abundance and survival. In cell-line screens, the estimates also highlighted candidate associations with drug sensitivity and gene dependency. BulkBridge can extend protein-level analyses to cohorts profiled by bulk RNA sequencing alone, and the approach could be adapted to other omics modalities.

## Introduction

Cellular phenotypes reflect genetic variation, epigenetic regulation, transcription, protein function and metabolism^1^. Profiling complementary molecular features in the same specimens can help characterize disease-associated pathways, prioritize therapeutic targets and identify protein markers of drug response^1, 2^. Public archives contain extensive collections of bulk RNA sequencing profiles^3^, yet matched protein measurements are often unavailable. The Genotype-Tissue Expression (GTEx) Consortium, for example, analysed RNA profiles from 15,201 samples^4^. A mass spectrometry study of the same resource quantified protein abundance in 201 specimens from 32 tissue types^5^.

This disparity raises the question of how well bulk RNA profiles can predict protein abundance. Messenger RNA provides the template for protein synthesis, but variation in various biological processes such as translation efficiency and protein turnover can weaken the correlation between protein abundance and cognate RNA expression^6^. In the Cancer Cell Line Encyclopedia (CCLE) database, subunits of several protein complexes covaried in abundance across cell lines despite weak co-expression of their transcripts^7^. The ProCan-DepMapSanger atlas (hereafter ProCan) also identified proteins whose associations with drug sensitivity or gene dependency were weakly reflected in their cognate transcripts^2^. Paired datasets allow us to test whether the wider transcriptome can help predict the abundance of individual proteins.

Existing methods differ in how they use the expression of other genes. Network-guided regression (STRING-OLS) limits the RNA predictors to the cognate transcript and transcripts encoding known interaction partners of the target protein^8^. DeepGxP learns nonlinear mappings from transcriptome-wide expression profiles to protein and phosphoprotein abundance^9^. MOSA and Flexynesis reconstruct molecular measurements from sample-level representations^10, 11^. T2Pdecoder aligns RNA and protein embeddings and decodes a protein profile from one RNA embedding per sample^12^. In these reconstruction methods, the decoder draws on a shared sample representation to predict each protein. For phenotype analyses, the estimates must capture how the abundance of a given protein varies across specimens. Agreement across proteins within a specimen can be high even when this between-sample variation is poorly captured^13^. We therefore asked whether representing each target gene in the context of the sample’s transcriptome would improve predictions of the corresponding protein across samples.

Transcriptome foundation models can learn such sample-specific representations during pretraining. For example, predicting masked expression values from those of other genes in the same sample encourages the encoder to learn dependencies among genes. A given gene can therefore have different representations in samples with different expression profiles. Geneformer, scGPT and scFoundation were developed for single-cell data^14-16^. BulkRNABert^17^, GeneRAIN^18^, OmicsFM-bulk^19^ and BulkFormer^20^ were pretrained on bulk RNA profiles. Public collections of bulk RNA profiles span diverse tissues, diseases, and experimental perturbations^3, 20^. We focused on models pretrained on bulk RNA because these profiles match the resolution of the protein measurements used here. We previously developed BulkFormer^20^, whose pretrained encoder can supply contextual gene representations for protein predictors fitted on paired RNA–protein data.

Here we introduce BulkBridge to estimate relative protein abundance from bulk transcriptomes. For each protein, a TabPFN regressor^21^ uses paired reference data to estimate abundance in a new sample. Its inputs are the contextual representation of the encoding gene from BulkFormer and transcriptome-wide principal component scores. We evaluated predictions in held-out cancer cell lines, in reciprocal transfer between proteomic cohorts and in patients with intrahepatic cholangiocarcinoma (iCCA)^22^. We then examined whether the predictions tracked abundance across samples for proteins with weak cognate RNA–protein coupling. We also assessed their use in analyses of survival, drug sensitivity, and gene dependency.

## Results

### BulkBridge estimates relative protein abundance from bulk RNA

BulkBridge predicts the relative abundance of individual proteins in a new sample from its bulk RNA profile and a paired RNA–protein reference. We evaluated predictions along two axes (**Fig. 1a**). Within-sample correlation measures agreement across proteins after standardization to each protein’s reference mean and standard deviation. Across-sample correlation measures how closely BulkBridge’s estimates track the abundances of a given protein across specimens. This variation is central to analyses linking protein abundance to a phenotype.

**Fig. 1.**
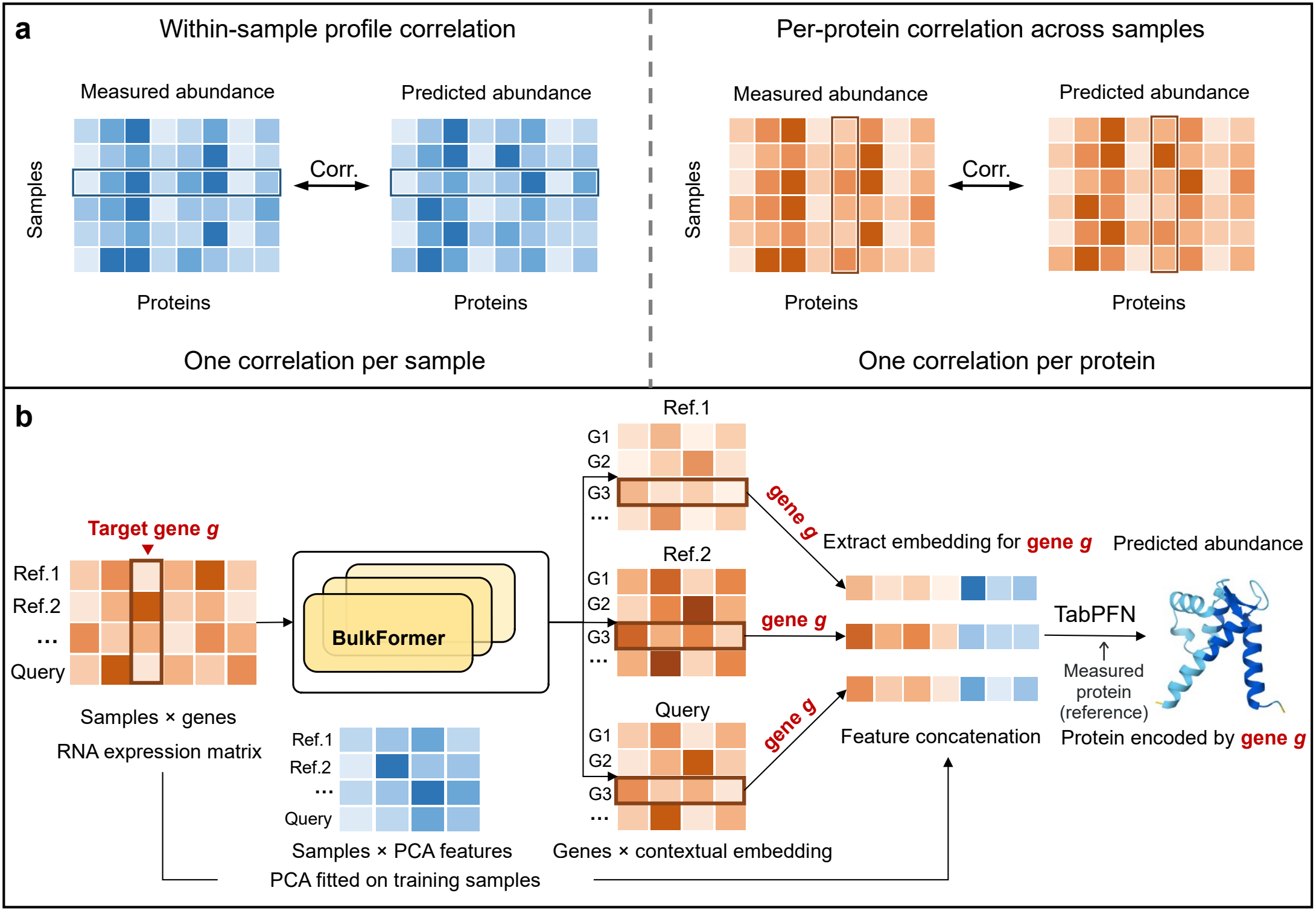
BulkBridge estimates relative protein abundance from bulk RNA. **a**, Within-sample Pearson correlation compares predicted and measured scores across proteins in one specimen, with each protein standardized to its own reference distribution (highlighted row). Per-protein correlation compares predicted and measured abundance for one protein across specimens (highlighted column). **b**, BulkFormer produces a contextual embedding (orange) of target gene *g* in each reference or query transcriptome. BulkBridge combines this embedding with RNA principal component scores (blue). The query is projected onto the principal components fitted to the reference RNA profiles. For each protein, a TabPFN-3.5 regressor uses the reference features and measured protein abundances to estimate relative abundance in the RNA-only query.

BulkFormer^20^ represents the gene encoding each target protein in the context of the sample’s transcriptome (**Fig. 1b**). BulkBridge concatenates that representation with scores from principal component analysis (PCA) fitted to the reference RNA profiles. A separate TabPFN-3.5 regressor^23^ conditions on the reference samples in which that protein was measured. Once the reference is established, each query requires only a bulk RNA profile. Predicted abundances are expressed in units of each protein’s reference standard deviation.

### BulkBridge significantly improves prediction within and across cell-line cohorts

We first tested whether BulkBridge could track variation in individual protein abundances across cancer cell lines held out from supervised fitting. ProCan^2^ provided 944 cell lines and 4,187 evaluable proteins, and CCLE^7^ provided 374 profiles from 367 cell lines and 7,960 proteins. In tenfold cross-validation, we held out all profiles of a given cell line together and evaluated pooled predictions on the same observations across methods. The comparators included five published approaches^8-12^, direct correlation with cognate RNA and ordinary least-squares (OLS) regression on that transcript.

BulkBridge achieved the highest mean per-protein Pearson *r* in both cohorts (**Fig. 2a,b**). In ProCan, *r* was 0.561 for BulkBridge and 0.485 for DeepGxP, the strongest comparator. The relative gain was 15.7%, with a paired difference of 0.076 (95% confidence interval (CI) 0.071–0.082). In CCLE, *r* was 0.592 for BulkBridge and 0.507 for STRING-OLS, a 16.7% relative gain (paired difference 0.085, 95% CI 0.076–0.093). We also assessed the reduction in squared error relative to predicting the reference mean (Q^2^). Mean per-protein Q^2^ increased by 45.5% in ProCan (0.344 versus 0.236 for DeepGxP) and 43.8% in CCLE (0.370 versus 0.257 for cognate-RNA OLS).

**Fig. 2.**
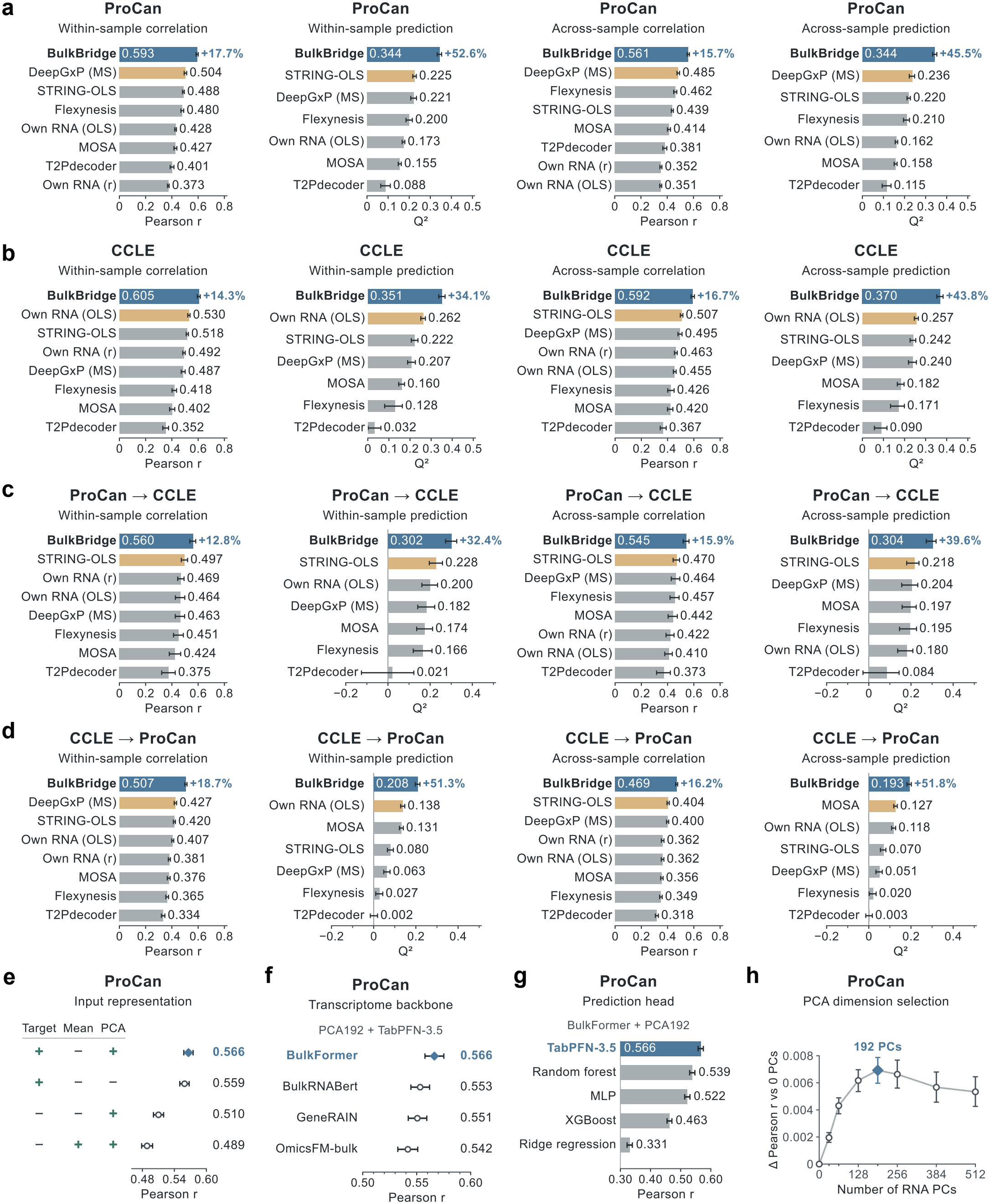
Cell-line benchmarks, cross-cohort transfer and model ablations. **a,b**, Tenfold cross-validation with entire cell lines held out in ProCan (**a**, 944 lines and 4,187 proteins) and the Cancer Cell Line Encyclopedia (CCLE, **b**, 374 profiles from 367 lines and 7,960 proteins). From left to right, bars show within-sample Pearson *r* and Q^2^ averaged over cell lines, followed by the corresponding across-sample metrics averaged over proteins. Predictions and measurements use the training-reference *z* scale. Own RNA (*r*) denotes direct correlations. Own RNA (OLS) predicts each protein from its cognate transcript by ordinary least-squares regression. **c,d**, Transfer from ProCan to CCLE (**c**, 64 profiles from 63 lines and 3,978 proteins) and from CCLE to ProCan (**d**, 640 lines and 4,015 proteins). Test cell lines were absent from the training cohort. After predictions were fixed, measurements from 304 shared lines were used to align assay scales for within-sample correlation and Q^2^. In **a–d**, percentages give the relative gain in the unrounded BulkBridge score (blue) over the best comparator for each metric (gold). **e–g**, ProCan ablations (921 profiles and 1,000 proteins) compare inputs (**e**), frozen encoders (**f**) and regressors (**g**) by mean per-protein Pearson *r*. Target, Mean and PCA denote the target-gene embedding, the mean gene embedding within each sample and 192 RNA principal component scores. **h**, Change in mean per-protein Pearson *r* relative to the target-gene embedding alone in the 200-protein ProCan development subset (944 profiles). The diamond marks the largest observed gain, at 192 components. In all panels, whiskers denote 95% percentile confidence intervals from 2,000 bootstrap resamples of cell-line identities.

BulkBridge also greatly improved agreement across proteins within each sample. Mean within-sample *r* rose by 17.7% in ProCan (0.593 versus 0.504 for DeepGxP) and 14.3% in CCLE (0.605 versus 0.530 for cognate-RNA OLS). The corresponding Q^2^ gains were 52.6% in ProCan (0.344 versus 0.225 for STRING-OLS) and 34.1% in CCLE (0.351 versus 0.262 for cognate-RNA OLS). The ranking of the comparators depended on the evaluation axis. In CCLE, for example, cognate-RNA OLS ranked first among comparators for within-sample correlation, but its mean per-protein *r* across cell lines was 0.455, below that of STRING-OLS.

We next tested whether the gains persisted when we trained on one cohort and predicted protein abundance in cell lines unique to the other (**Fig. 2c,d**). Transfer from ProCan to CCLE gave a mean per-protein *r* of 0.545 across 3,978 proteins in 63 lines absent from ProCan, 15.9% above STRING-OLS (0.470). In the reverse direction, BulkBridge reached 0.469 across 4,015 proteins in 640 lines absent from CCLE, 16.2% above STRING-OLS (0.404). After we aligned the assay scales using shared cell lines, mean per-protein Q^2^ reached 0.304 in ProCan-to-CCLE transfer, 39.6% above STRING-OLS (0.218). In CCLE-to-ProCan transfer, Q^2^ reached 0.193, 51.8% above MOSA (0.127). In these two directions, the relative gains over the best comparator for each metric were 12.8% and 18.7% for within-sample *r*, and 32.4% and 51.3% for within-sample Q^2^. **Supplementary Table S1** also reports results for all target cell lines.

### Target-gene representations significantly improve prediction over sample-level summaries

To assess the contribution of the target-gene representation, we varied the model inputs in a matched ProCan panel comprising 1,000 proteins and 921 profiles compatible with all four encoders. We stratified the proteins by detection frequency and median cognate RNA expression. Combining the target-gene representation with 192 RNA principal components gave a mean per-protein *r* of 0.566 (**Fig. 2e**). This was a 1.3% improvement over the best alternative, the target-gene representation alone (0.559, paired difference 0.007, 95% CI 0.006–0.008). Using the principal components alone yielded a mean correlation of 0.510. With the same principal components, the target-gene representation yielded a 15.9% higher mean *r* than the mean representation across genes in the same sample (0.489, paired difference 0.078, 95% CI 0.074–0.081).

We then varied the encoder and regressor separately. With the other components fixed, BulkFormer reached a mean per-protein *r* of 0.566, 2.4% above the strongest alternative encoder, BulkRNABert (0.553). GeneRAIN and OmicsFM-bulk reached 0.551 and 0.542, respectively (**Fig. 2f**). With identical inputs, TabPFN achieved a mean correlation of 0.566, 5.2% higher than that of the best alternative regressor, a random forest (0.539). A multilayer perceptron, XGBoost and ridge regression reached 0.522, 0.463 and 0.331, respectively (**Fig. 2g**). In the 200-protein subset used for rank selection, 192 components gave the largest gain over the target-gene representation alone (Δ*r* = 0.0069, 95% CI 0.0060–0.0079). This corresponded to a relative improvement of 1.3% (**Fig. 2h** and **Supplementary Table S2**).

### BulkBridge tracks proteins weakly correlated with their cognate RNA

We next asked how often BulkBridge tracks protein abundance when cognate RNA is a weak proxy. We used a threshold of 0.50 for both the absolute RNA–protein correlation and the signed prediction–protein correlation. For 1,785 of 4,187 ProCan proteins (42.6%) and 2,373 of 7,960 CCLE proteins (29.8%), only the prediction–protein correlation reached this threshold (**Fig. 3a,b**). After the lineage adjustment described in Methods, 1,231 ProCan proteins (29.4%) and 1,755 CCLE proteins (22.0%) fell into this category (**Supplementary Table S3**).

**Fig. 3.**
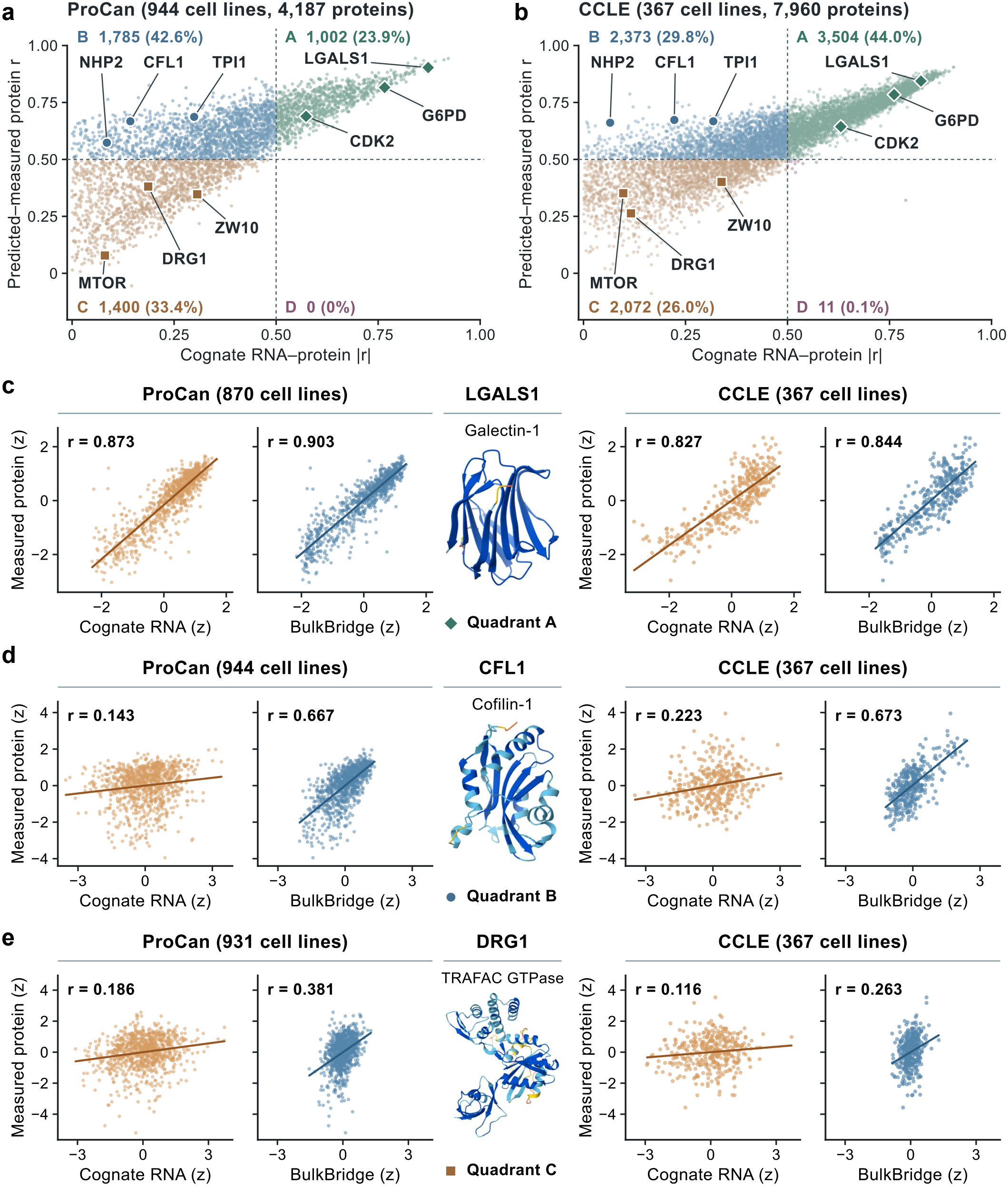
Protein prediction across cell lines for targets with weak cognate RNA–protein correlation. **a,b**, Each point is one protein in ProCan (**a**, 944 cell lines and 4,187 proteins) or CCLE (**b**, 367 lines and 7,960 proteins). The horizontal axis shows the absolute Pearson correlation of cognate RNA with measured protein abundance. The vertical axis shows the signed correlation of out-of-fold BulkBridge predictions with the same measurements. Dashed lines mark 0.50. Both correlations reach the threshold in A and neither reaches it in C. Only the prediction correlation reaches the threshold in B, and only the cognate RNA correlation does so in D. Percentages use all scored proteins in the cohort as the denominator. **c–e**, Galectin-1 (LGALS1, **c**), cofilin-1 (CFL1, **d**) and DRG1 (**e**) illustrate quadrants A, B and C, respectively. Scatterplots compare measured protein abundance with cognate RNA (ochre) and BulkBridge predictions (blue) in training-fold *z*-score units. Each point is a matched profile. Least-squares fits and signed Pearson correlations give each cell line the same total weight. Ribbon diagrams show human protein models from the AlphaFold Protein Structure Database, coloured by per-residue prediction confidence.

The relationship between RNA–protein coupling and prediction accuracy varied across proteins. Galectin-1 (LGALS1), a lectin implicated in tumour immune evasion^24^, correlated strongly with its cognate RNA in ProCan and CCLE (*r* = 0.873 and 0.827) and with BulkBridge predictions (0.903 and 0.844) (**Fig. 3c**). Cofilin-1 (CFL1) showed weak RNA–protein correlations (0.143 and 0.223) and substantially stronger correlations with the BulkBridge predictions (0.667 and 0.673) (**Fig. 3d**). Cofilin regulates actin turnover and directional migration in carcinoma cells^25^, and LIM kinase modulates its activity through phosphorylation^26^. The assays used here measured total cofilin-1 abundance.

Developmentally regulated GTP-binding protein 1 (DRG1) was more difficult to predict. Correlations with measured DRG1 abundance increased from 0.186 for cognate RNA to 0.381 for BulkBridge in ProCan and from 0.116 to 0.263 in CCLE. Both prediction correlations remained below 0.50 (**Fig. 3e**). Co-expression of the binding partner DFRP1 can increase DRG1 protein accumulation^27^. Direct measurements of partner abundance or protein turnover would help determine whether partner-dependent stability contributes to the variation unexplained by the model.

### Protein abundance inference and survival associations in iCCA

To assess how well BulkBridge predicted protein abundance in tumours, we evaluated it in 208 patients from the Fudan iCCA cohort^22^. For the 5,612 proteins evaluated by all methods, the mean across-patient *r* reached 0.684 (95% CI 0.671–0.696), 10.4% above the strongest comparator, DeepGxP (0.620). Mean per-protein Q^2^ reached 0.487, a 22.7% gain over DeepGxP (0.397). Within patients, mean *r* and Q^2^ were 0.693 and 0.472, respectively, representing gains of 11.8% and 24.1% over DeepGxP (0.620 and 0.380) (**Fig. 4a**).

**Fig. 4.**
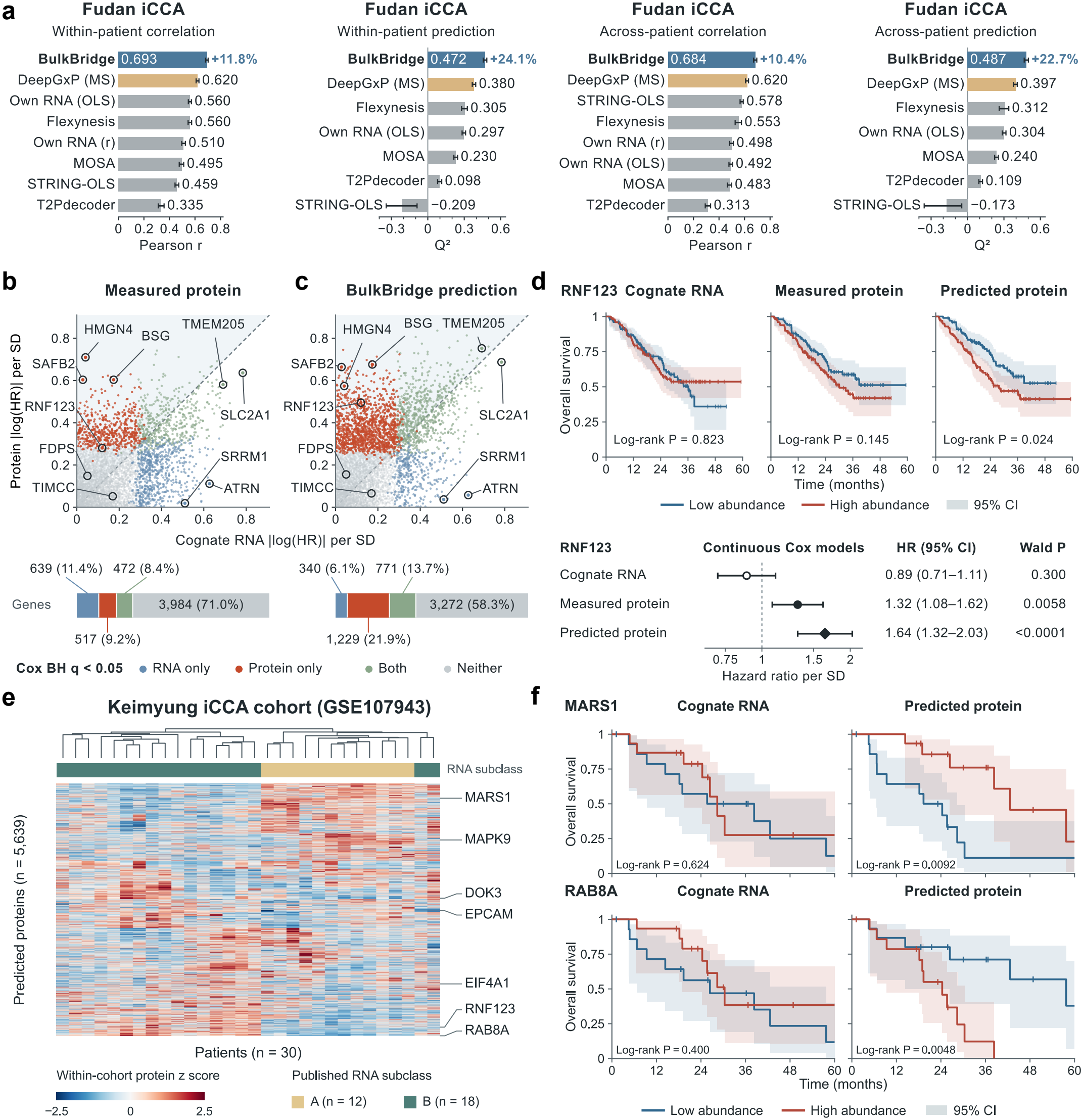
Protein abundance prediction and overall survival associations in intrahepatic cholangiocarcinoma. **a**, Tenfold cross-validation with patients held out in the Fudan cohort (208 patients and 5,612 proteins). From left to right, bars show mean within-patient Pearson *r* and Q^2^, then mean per-protein *r* and Q^2^ across patients, on the training-fold *z* scale. Whiskers denote 95% percentile confidence intervals from 2,000 paired bootstrap resamples of patients. Percentages indicate relative gains over the best comparator for each metric (gold), calculated from unrounded scores. **b,c**, Associations with overall survival in Fudan for 5,612 genes (201 patients, 80 deaths). Each point compares the absolute log hazard ratios per standard deviation of cognate RNA and measured (**b**) or out-of-fold predicted (**c**) protein. The diagonal marks equal magnitudes. Colours and stacked bars indicate the significant readouts (univariable Cox models, two-sided Wald tests, Benjamini–Hochberg *q* < 0.05 within each readout). **d**, Kaplan–Meier curves stratified by the median of each RNF123 readout (100 high, 101 low). The forest plot shows hazard ratios per standard deviation, 95% Wald confidence intervals and two-sided Wald *P* values. **e**, Predicted abundance of 5,639 proteins in 30 Keimyung iCCA tumours (GSE107943) using the fixed Fudan reference. Rows are standardized across patients. The dendrogram uses correlation distance and average linkage. The strip shows published RNA subclasses. **f**, Exploratory median-split survival curves for MARS1 and RAB8A, selected using outcomes in the same 30 patients (17 deaths, 15 patients per group). Both associations with predicted protein abundance had a proteome-wide Cox *q* value of 0.104. In **d,f**, ticks mark censoring, shading indicates pointwise 95% confidence intervals and labels report nominal two-sided log-rank *P* values.

It is then important to explore whether predictions for held-out patients captured associations between protein abundance and overall survival. The analysis included 201 Fudan patients with follow-up (80 deaths). In total, 1,111 transcripts, 989 measured proteins and 2,000 out-of-fold predicted proteins were associated with survival at a 5% false discovery rate (FDR) within each readout. For 517 of these measured proteins and 1,229 of these predicted proteins, the corresponding transcripts fell short of this threshold (**Fig. 4b,c**). These counts reflect separate tests for each readout. In paired comparisons, no difference in association strength favouring measured or predicted protein over cognate RNA reached significance at a 5% FDR (**Supplementary Table S4**).

RNF123 illustrates how the two protein readouts can agree even when the association with cognate RNA is weak. Higher measured RNF123 abundance was associated with shorter survival (hazard ratio (HR) per standard deviation 1.32, 95% CI 1.08–1.62), as was higher predicted abundance (HR 1.64, 95% CI 1.32–2.03). For cognate RNA, the HR was 0.89 (95% CI 0.71–1.11) (**Fig. 4d**). Median-split log-rank *P* values were 0.823, 0.145 and 0.024 for RNA, measured protein, and predicted protein, respectively. RNF123, also known as KPC1, promotes processing of NF-κB1 p105 to p50. Enhancing this processing restricted tumour growth in experimental models^28^. Measuring both forms in iCCA could help interpret the association with total RNF123 abundance.

### Survival associations in an independent RNA-only iCCA cohort

We next tested whether the survival associations identified in Fudan had the same direction in an independent cohort. Using all 208 Fudan patients as a fixed reference, we estimated the abundance of 5,639 proteins in 30 Keimyung iCCA tumours (GSE107943)^29^ (**Fig. 4e**). As Keimyung lacked matched proteomic measurements, we evaluated the predictions through their associations with survival. In Fudan, 839 proteins met the joint criterion for concordant survival associations of measured and predicted abundance. Of these, 768 showed the same direction of association in Keimyung. Thirty-six also met the 5% FDR threshold within the Fudan-defined set. No association met that threshold across all 5,639 predictions (**Supplementary Table S5**).

MARS1 and RAB8A illustrate two exploratory signals from the full screen (**Fig. 4f**). Higher predicted MARS1 protein abundance was associated with longer survival (HR 0.28, 95% CI 0.13–0.60), and higher predicted RAB8A protein abundance was associated with shorter survival (HR 2.82, 95% CI 1.53–5.22). Median-split log-rank *P* values were 0.0092 and 0.0048 for the predicted proteins, versus 0.624 and 0.400 for the corresponding RNAs. MARS1 charges tRNA with methionine^30^, and Rab8 participates in basolateral vesicle trafficking^31^. We selected and evaluated both examples in the same 30 patients (17 deaths), and both had a proteome-wide Cox *q* value of 0.104.

### Phenotype associations in drug-sensitivity and gene-dependency screens

We next asked whether drug sensitivity was more closely associated with predicted protein abundance or cognate RNA. We linked predictions based on the full 944-line ProCan reference to the PRISM screen^32^. For 1,136 of 1,447 drugs (78.5%), predicted protein abundance showed a higher mean absolute correlation with sensitivity across the same 4,144 genes. Cognate RNA showed a higher mean absolute correlation for the remaining 311 drugs (**Fig. 5a**). The median difference between the two readouts (predicted protein minus RNA) was 0.0056. When we excluded cell lines from donors represented in ProCan, predicted protein abundance showed the higher mean absolute correlation for 915 of 1,443 evaluable drugs (63.4%). The median difference was 0.0037 (**Supplementary Table S6**).

**Fig. 5.**
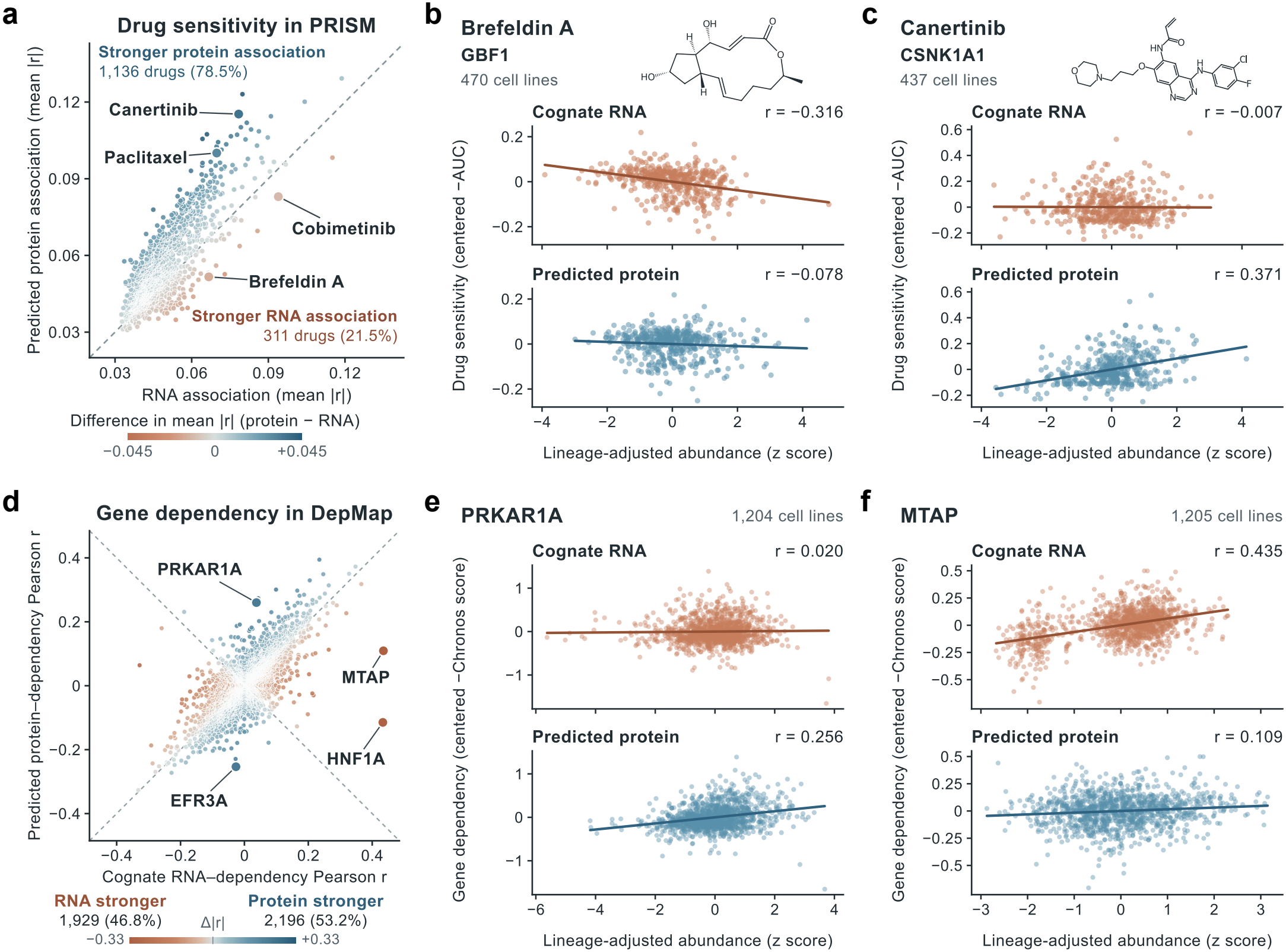
Associations with drug sensitivity and gene dependency in cell lines. Protein predictions used paired RNA and protein measurements from 944 ProCan cell lines. The main screens included lines present in ProCan. Abundance readouts and phenotypes were centred within lineage. **a**, Each point is one of 1,447 drugs in the PRISM Repurposing secondary screen. The axes show the mean absolute Pearson correlation of sensitivity with cognate RNA (horizontal) or predicted protein abundance (vertical). For each gene, correlations were calculated across matched cell lines. Their absolute values were then averaged over the same 4,144 genes. Sensitivity is the negative area under the viability dose–response curve. **b,c**, Associations of brefeldin A sensitivity with GBF1 RNA and predicted GBF1 abundance (**b**, 470 lines), and of canertinib sensitivity with the corresponding CSNK1A1 readouts (**c**, 437 lines). **d**, Each point is one of 4,125 genes. Axes show signed correlations between dependency on that gene and either cognate RNA (horizontal) or predicted abundance (vertical). Dependency is the negative DepMap Chronos gene-effect score. In **a,d**, dashed lines mark equal absolute association strength. Colour indicates the difference between readouts (predicted protein minus RNA) in mean absolute correlation per drug in panel a and absolute correlation per gene in panel d. Percentages indicate the proportion of drugs or genes for which each readout had the stronger association. **e,f**, Dependency on PRKAR1A (**e**, 1,204 lines) or MTAP (**f**, 1,205 lines). In **b,c,e,f**, points represent cell lines and the expression readouts are shown as lineage-adjusted *z* scores. Solid lines denote least-squares fits and Pearson *r* is signed. The PRKAR1A RNA outlier MM576 was excluded post hoc from the plots in **e** and included in **d**.

Individual drug–gene pairs illustrated both patterns. Across 470 lines, brefeldin A sensitivity correlated more strongly with GBF1 RNA (*r* = −0.316) than with predicted GBF1 protein abundance (−0.078) (**Fig. 5b**). Increased expression of this Golgi guanine nucleotide exchange factor confers brefeldin A resistance in experimental systems^33^. Canertinib sensitivity correlated more strongly with predicted CSNK1A1 protein abundance (*r* = 0.371) than with CSNK1A1 RNA (−0.007) across 437 lines (**Fig. 5c**). In 112 lines whose donors were absent from ProCan, the corresponding correlations were 0.471 and 0.137. Canertinib inhibits ERBB-family kinases^34^, and CSNK1A1 encodes casein kinase 1α, which primes β-catenin for phosphorylation^35^. These findings identify CSNK1A1 as a candidate for direct measurement in studies of canertinib response.

We next compared how closely each readout tracked dependency on the corresponding gene in DepMap Chronos^36^. Predicted protein abundance showed the stronger absolute correlation for 2,196 of 4,125 genes (53.2%), compared with 1,929 genes for RNA. The median difference in absolute correlation was 0.0023 (**Fig. 5d**). Among lines from donors absent from ProCan, the corresponding median was 0.0032 across 4,119 evaluable genes (**Supplementary Table S7**). After excluding one extreme RNA observation, we found that predicted PRKAR1A protein abundance tracked PRKAR1A dependency more closely than did its transcript (*r* = 0.256 versus 0.020) (**Fig. 5e**). PRKAR1A encodes a regulatory subunit of cAMP-dependent protein kinase A, and inactivating variants cause Carney complex^37^.

For MTAP, cognate RNA tracked dependency on the same gene more closely than did predicted protein abundance (*r* = 0.435 versus 0.109) (**Fig. 5f**). MTAP encodes a methionine-salvage enzyme and is frequently co-deleted with *CDKN2A* in cancer^38^. Stratifying cell lines by copy number could help establish whether deletion accounts for the stronger RNA association.

## Discussion

BulkBridge uses the expression context of each gene to estimate the relative abundance of its protein across samples. The matched ablation in ProCan suggests that retaining the identity of the target gene contributes more to prediction than adding a broad summary of sample-level RNA variation. The modest gain from adding RNA principal components indicates that a sample-level summary can significantly complement a target-specific representation (**Fig. 2e**).

Gene context may be informative because coordinated transcription can mark cellular states in which protein synthesis or turnover varies^6^. Subunits of protein complexes can also covary more strongly in abundance than their corresponding transcripts^7^. Many proteins with weak cognate RNA correlations met the prediction threshold after lineage adjustment. For sparsely represented lineages, this analysis used the overall training mean, so some between-lineage variation may remain. Perturbation experiments with direct protein measurements could distinguish causal regulators from markers of a shared state. Changes in protein stability that leave little trace in RNA expression are likely to remain difficult to infer.

The paired reference also determines which proteins can be estimated and sets the scale of the predictions. For rarely detected proteins, too few measurements may be available to fit a regressor. In reciprocal transfer, the model tracked variation in protein abundance across cell lines. Comparing prediction errors across assays required calibration using lines measured in both cohorts. ProCan informed the choice of PCA rank and encoder. Transfer from ProCan to CCLE tested those choices in a separate cohort. In the reverse direction, ProCan served as both the development and test cohort. In patient cohorts, tumour purity can also alter bulk profiles^39^. Independent cohorts with paired protein measurements would help establish how well predictions transfer across patient populations and how to calibrate them.

The phenotype analyses illustrate both the potential and the limitations of these estimates. Each estimate is a function of multiple transcripts. A stronger association with predicted protein abundance than with cognate RNA may therefore reflect a broader expression programme. In Fudan, the measured RNF123 protein abundance provided a check on the direction of the survival association. In Keimyung, where protein measurements were unavailable, survival associations met the FDR threshold only within the Fudan-defined set. The main cell-line screens included some lines from the paired reference. In the donor-disjoint analyses, differences in association strength were small on average. Direct protein measurements and comparisons with multigene RNA predictors, with clinical covariates where available, would help assess the additional predictive value of the candidate markers.

With suitable paired reference data, the same strategy could be tested for other molecular traits. For phosphoproteomics, a site-specific predictor could use the contextual representation of the gene encoding the parent protein^9^. Matched total-protein data would help distinguish changes in phosphorylation from changes in parent protein abundance^40^. Metabolite prediction could incorporate the representations of genes encoding enzymes that produce or consume the metabolite. Comparisons with direct measurements in independent samples would establish which of these extensions are feasible.

## Methods

### Study design and paired reference cohorts

We evaluated BulkBridge in cell-line and tumour cohorts with paired RNA and protein measurements. The two cell-line references came from ProCan^2^ and the Cancer Cell Line Encyclopedia (CCLE)^7^. We retained 944 ProCan profiles from 944 cell lines and 374 CCLE profiles from 367 distinct lines. The published normalized log□ protein abundances were measured by data-independent acquisition mass spectrometry in ProCan and tandem mass tag mass spectrometry in CCLE. We matched RNA and proteomic records by cell-model identifier and mapped each protein to the Ensembl identifier of its encoding gene. We reconciled donor and cell-model aliases before assigning folds and kept all replicates of a given cell line in the same fold. We masked missing protein values during fitting and scoring.

For the patient reference, we used tumour tissue from the Fudan iCCA cohort^22^. We selected one pair of tumour RNA and protein profiles per patient and retained observed values from the published panel of median-normalized log□ protein abundances. The 208 patients provided 5,639 candidate targets. All methods were evaluated on the same 5,612 proteins and 1,167,296 patient–protein observations.

We fitted all patient models using protein measurements from Fudan. We used existing molecular and clinical data. The original studies report participant consent and ethics approvals^22, 29^.

### Gene representations and reference RNA principal components

We first log-transformed gene-level RNA abundance. TPM denotes transcripts per million, and *i* and *g* index samples and genes.

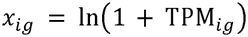

We aligned unversioned Ensembl identifiers to the 20,010-gene vocabulary of BulkFormer^20^. The encoder used a graph convolution over the published gene interaction graph followed by 12 Performer layers, each with eight attention heads and a hidden dimension of 640. We used the missing-value token (−10) for unavailable genes and retained observed zeros. We processed each transcriptome separately with the encoder frozen, in evaluation mode and with random masking disabled. We retained the contextual features at the target-gene token and omitted the three accompanying sample statistics. The encoder weights were shared across cohorts. We could not establish the extent of overlap between the benchmark cohorts and the encoder’s RNA-only pretraining corpus. The holdouts described here apply to supervised RNA–protein fitting.

For the transcriptome-wide features, we estimated mean expression for each gene from observed training values and imputed missing entries with that mean. We discarded features with training variance at or below 10^−12^ and scaled retained features by their training standard deviation.

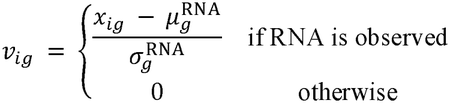

For these gene-level estimates, replicate profiles from each cell line had a combined weight of one. We fitted centred PCA to the standardized reference rows and projected each held-out sample onto the first *K* reference components.

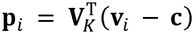

The columns of the loading matrix are the retained principal component vectors, and *c* is the fitted centre. Cell-line PCA used the eigendecomposition of the reference Gram matrix, with the sign of each component chosen so that its largest absolute loading was positive. For the patient cohort, we used cuML PCA with the full solver and no whitening. We used 192 components for cell lines and 186 for the patient cohort, the largest rank supported by centred PCA across all patient training folds.

### Protein-specific regression and tenfold validation

BulkBridge models each target protein separately. For target gene *g* in sample *i*, we concatenated the 640-dimensional target-gene vector *h* with the RNA principal component scores *p*.

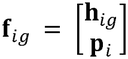

This produced 832 features for cell lines and 826 for patients. We expressed each observed protein abundance *a* in units of its training-reference standard deviation after subtracting the training-reference mean.

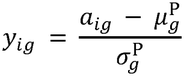

When estimating these protein statistics, we gave each cell line with a measured value equal total weight. In cell-line training folds, eligible targets required measurements in at least 50 distinct cell lines, at least 70% protein coverage, at least 90% cognate RNA coverage and a protein standard deviation above 10□□. In each patient training fold, we required measurements in at least 20 patients, at least 80% protein coverage and the same standard deviation threshold. Each reference profile with a measured value for the target protein contributed once to its regression context.

We used TabPFN-3.5^23^ (Python package version 9.2.0) with the fixed regression checkpoint, automatic inference precision and automatic ensemble size (eight estimators in the benchmark configuration). For the full cell-line reference, we used the random seed 20261021. For cell-line fold *f*, the seed was 20261021 plus 1,000 times *f*. The point estimate for query *q* and protein *g* was the conditional mean given the query features and paired reference context.

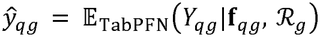

Within each training split, we called *fit* separately for each eligible protein to construct its regression context from the observed feature–label pairs. All regressors shared the same frozen TabPFN weights. We pooled predictions across ten outer folds and evaluated all comparators on the same set of observed sample–protein pairs. Per-protein correlations required at least 20 evaluable cell lines per target.

### Comparator methods and ablation experiments

We evaluated two single-gene comparators. For the first, we correlated cognate RNA expression directly with measured protein abundance. For the second, we fitted an OLS model with an intercept and slope to place transcript expression *x* on the protein abundance scale. We estimated both coefficients from the training data and evaluated predictions using correlation and Q^2^.

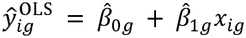

We also compared five published approaches configured to take RNA alone at prediction time^8-12^. STRING-OLS used the target transcript and the available transcripts encoding high-confidence interaction partners identified in STRING (combined score ≥800). DeepGxP was evaluated using its mass spectrometry output. MOSA reconstructed the protein profile from the observed RNA profile. Flexynesis used its cross-modal encoder–decoder with continuous protein outputs. T2Pdecoder used its two-stage RNA–protein alignment and decoding architecture fitted to standardized protein targets. For methods requiring tuning or early stopping, we selected hyperparameters or epoch counts using only source training data.

To assess the contribution of each model component, we selected 1,000 ProCan proteins covered by all four encoder vocabularies. We sampled 50 targets per stratum across 20 strata defined jointly by detection frequency and median cognate RNA expression. Ten targets per stratum formed a 200-protein development subset. We compared 0, 32, 64, 128, 192, 256, 384 and 512 components in that subset using identical folds in the 944-line reference. We chose the rank with the highest pooled per-protein Pearson correlation, breaking ties first by higher Q^2^ and then by lower rank. For the common 1,000-protein panel, we used the 921 profiles compatible with all encoders. We tested the target-gene embedding and PCA scores separately. In a further comparison, we retained the PCA scores and replaced the target-gene embedding with the mean gene embedding for each sample. To compare encoders, we replaced BulkFormer with OmicsFM-bulk^19^, GeneRAIN^18^ or BulkRNABert^17^. To isolate the effect of the regressor, we kept the input features fixed and compared TabPFN with a random forest, a multilayer perceptron, XGBoost and ridge regression. ProCan benchmark data informed both rank and encoder selection, so the within-cohort scores for ProCan reflect these choices.

### Reciprocal transfer and prediction metrics

For reciprocal transfer, we used the full source cohort to estimate RNA and protein standardization parameters and to fit PCA and the protein-specific regressors. We then predicted protein abundance from RNA profiles in the target cohort. We reported results separately for lines unique to the target cohort and for all target lines. The protein sets differed by transfer direction because each protein required sufficient coverage in the source cohort and measured values in the target cohort. After fixing the predictions, we used 304 shared cell lines to align the two assay scales for within-sample correlation and Q^2^. When scoring all target lines, we excluded each shared line from its own calibration set.

For across-sample performance, we correlated predictions with measurements for each protein and averaged finite correlations over proteins. Replicates with an observed value had a combined weight of one per cell line. For within-sample performance, we correlated predicted and measured standardized abundances across proteins in each profile and averaged the scores by biological identity. In the following expression for the weighted Pearson correlation, *u* and *v* are the paired values, *w* is the evaluation weight and *j* indexes matched positions. The bars denote weighted means.

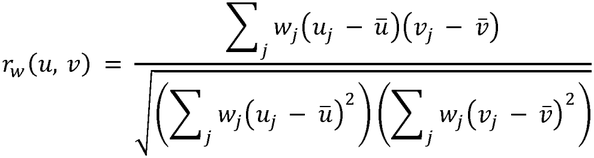

The predictive coefficient Q^2^ measures the reduction in squared error relative to predicting the reference mean. Here *y* is the measured reference-standardized abundance, ŷ is the prediction and zero corresponds to the protein’s reference mean.

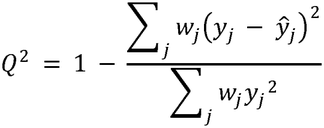

We omitted undefined correlations and Q^2^ values with zero denominators. For each benchmark, axis and metric, we calculated the relative gain over the highest-scoring comparator using unrounded scores.

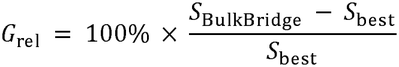

We calculated 95% percentile confidence intervals from 2,000 bootstrap resamples of cell lines or patients. We kept all records from each cell line or patient together and used identical draws for paired comparisons between methods. **Supplementary Tables S1 and S2** give the estimates and paired comparisons.

### Protein classes and sensitivity to cell lineage

To identify proteins that BulkBridge could track despite weak cognate RNA–protein coupling, we calculated two correlations for each protein. We used the absolute correlation of measured abundance with cognate RNA and the signed correlation with out-of-fold predictions.

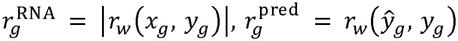

Here *x, y* and ŷ denote cognate RNA, measured abundance and out-of-fold predicted abundance for target *g*. Values at or above 0.50 defined the high group on either axis. To assess sensitivity to lineage, we centred each observed readout using lineage means estimated in the corresponding outer training fold. We centred predicted abundance on the training-fold lineage mean of the measured protein. When a lineage contained fewer than 20 weighted training identities, we used the overall mean for the corresponding training fold. We then recalculated the correlations and reassigned each protein to a quadrant (**Supplementary Table S3**). Representative human protein structures in **Fig. 3** were obtained from the AlphaFold Protein Structure Database^41^ and coloured by per-residue prediction confidence.

### Survival analysis in the Fudan and Keimyung cohorts

The independent Keimyung cohort (GSE107943)^29^ comprised 30 iCCA tumours with RNA profiles and follow-up. We converted the published expression values from reads per kilobase per million mapped reads (RPKM) to transcripts per million before log transformation and projection onto the Fudan reference components.

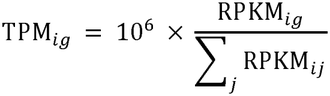

The denominator is the sum of RPKM values across all genes included in the normalization for sample *i*. We used the resulting protein predictions for survival analysis and standardized the predictions for each protein across the 30 patients for the descriptive heatmap. Patient clustering used correlation distance and average linkage. The heatmap displays the published RNA subclasses as annotations.

Overall survival was analysed with right censoring. For the 201 Fudan patients with follow-up, we used out-of-fold protein predictions. We fitted separate univariable Cox models^42^ for cognate RNA, measured protein and predicted protein, with each marker scaled to one cohort standard deviation. For time *t* and scaled marker *z*, the hazard and hazard ratio were

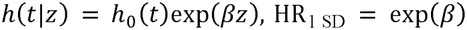

Here h□ is the baseline hazard and β is the log hazard ratio per standard deviation. We used Efron’s method for tied event times^43^, performed two-sided Wald tests and calculated 95% Wald confidence intervals for the hazard ratios.

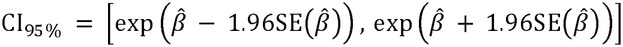

For **Fig. 4b,c**, we applied the Benjamini–Hochberg procedure^44^ to the 5,612 matched genes separately for each readout. We also tested, for each gene, whether the absolute log hazard ratio was larger for measured or predicted protein abundance than for cognate RNA. We applied the same correction jointly to both sets of paired tests (**Supplementary Table S4**). For the Kaplan–Meier plots, we divided patients at the cohort median for each marker and compared the groups using a two-sided log-rank test. The continuous Cox estimates use the full range of marker values.

We fixed the full Fudan reference before analysing survival in Keimyung. To define the Fudan-supported set, we used the Wald *P* values for measured and out-of-fold predicted protein abundance in Fudan. When the two Cox coefficients agreed in sign, the conjunction *P* value was the larger of the two. Targets with discordant signs received a value of one.

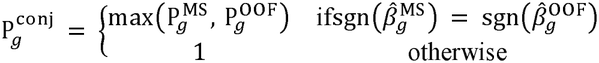

Here *g* indexes proteins, and MS and OOF denote measured and out-of-fold predicted protein, respectively. Benjamini–Hochberg adjustment at 5% in Fudan identified 839 targets. In Keimyung, we assessed concordance in the direction of association and controlled the FDR separately across all 5,639 predictions and within the 839-target set defined in Fudan. Cognate RNA was estimable for 5,601 genes. Sensitivity analyses included age and stage where available. The MARS1 and RAB8A examples were selected using Keimyung outcomes, and their log-rank *P* values are nominal (**Supplementary Tables S4 and S5**).

### Drug-response and gene-dependency analyses

For the cell-line screens, we conditioned BulkBridge on all 944 ProCan lines and generated 4,145 protein estimates in each of 1,692 lines with eligible bulk RNA. We then matched these lines to drug sensitivity data from PRISM Repurposing^32^ or gene dependency data from DepMap Chronos^36^. The main analyses included lines present in the protein reference. Sensitivity analyses were restricted to lines whose registered donor was absent from that reference.

PRISM sensitivity to drug *d* in cell line *i* was the negative area under the viability dose–response curve.

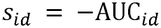

We retained one eligible assay per compound and required at least 40 matched lines. For each of 1,447 drugs, we compared the two readouts using matched cell lines for each drug–gene pair. We centred drug sensitivity, cognate RNA expression and predicted protein abundance within each lineage. For each quantity *v*, the centred value was its observed value in line *i* minus the matched-set mean for lineage L□.

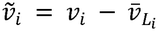

For readout *a*, either RNA or predicted protein abundance, we calculated the Pearson correlation with drug sensitivity across matched cell lines for each gene. We then averaged the absolute correlations across the same 4,144 genes for each drug.

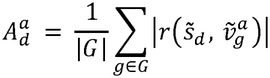

Here G is the set of matched genes. Correlations for individual drug–gene examples retain their signs. For DepMap 26Q1, we defined dependency on gene *g* in cell line *i* as the negative Chronos gene-effect score.

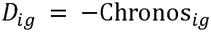

For each of 4,125 genes, we correlated dependency with cognate RNA expression and predicted protein abundance across matched lines after centring within lineages. The difference in association strength was

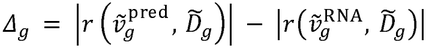

We excluded one extreme lineage-adjusted PRKAR1A RNA observation (MM576, −10.85 standard deviations) post hoc from both scatterplots in **Fig. 5e**. The all-gene comparison retained this cell line. **Supplementary Tables S6 and S7** include the full and donor-disjoint results.

## Data availability

The ProCan mass-spectrometry measurements are available through Sanger Proteomics (ProteomeXchange PXD030304), and the matched RNA profiles are available through Cell Model Passports and DepMap downloads. CCLE protein and RNA data are available through the CCLE portal and DepMap^2, 7^. The Fudan molecular and clinical data are available under NODE OEP001105 and in the original study^22^. Keimyung RNA profiles and follow-up data are available from GEO GSE107943^29^.

Drug-response data are available in the PRISM Repurposing 19Q4 release^32^. The DepMap 26Q1 release provides Chronos gene-effect scores and cell-line annotations^36^. **Supplementary Tables S1–S7** are supplied as a single Excel workbook with a guide to datasets, endpoints and denominators.

## Code availability

The BulkBridge web server (http://www.cuilab.cn/bulkbridge/) estimates relative protein abundance from human bulk RNA-seq data. The BulkBridge implementation, installation instructions, an example workflow, cell-line fold assignments, scoring utilities and aggregate benchmark results are available at github.com/KangBoming/BulkBridge. The encoder and associated resources are available from BulkFormer^20^. Instructions for accessing the regressor and its checkpoint are available from Prior Labs^23^. The BulkBridge repository documents the analysis environment and provides checkpoint checksums.

## Acknowledgements

This work was supported by the National Natural Science Foundation of China (grants 32650253 and 32671943).

## Author contributions

B.K. and Q.C. conceived the study and designed the experiments. B.K. developed the model, performed the computational experiments, analyzed the data and drafted the manuscript. Q.F. analyzed the data. J.Y. took part in the discussion. Q.C. and C.C. supervised the work, revised the manuscript and secured funding.

